# Distinct roles of qE and PGR5 in protecting the photosynthetic machinery under submergence in *Arabidopsis thaliana*

**DOI:** 10.64898/2026.12.20.775686

**Authors:** Sae Bekki, Ai Ohnishi, Hajime Wada, Koichi Kobayashi

**Author notes:** Corresponding author: Koichi Kobayashi, Faculty of Liberal Arts, Science and Global Education, Osaka Metropolitan University, 2-1-132 Morinomiya, Joto-ku, Osaka-shi, Osaka 536-8525, Japan.

## Abstract

Submergence restricts gas exchange in terrestrial plants, limiting CO_2_ availability and potentially increasing excitation pressure on the photosynthetic electron transport chain. However, how terrestrial plants protect their photosynthetic machinery under submergence remains poorly understood. Here, we investigated photoprotective responses to submergence in *Arabidopsis thaliana*, focusing on non-photochemical quenching (NPQ) and PROTON GRADIENT REGULATION 5 (PGR5). Submergence decreased PSII photochemical efficiency and enhanced energy-dependent quenching (qE), and these responses were suppressed by bicarbonate addition, indicating that CO_2_ limitation triggers enhanced energy dissipation. Analysis of *npq1-2* and *npq4-1* demonstrated that qE-related mechanisms protect PSII from photoinhibition under submergence. PGR5-deficient mutants also showed reduced NPQ but substantially more severe photodamage. In *pgr5* mutants, illumination under submergence strongly impaired PSI-associated electron transport, whereas PSI function was largely preserved in the wild type, *npq1-2*, and *npq4-1*. Moreover, *pgr5* mutants exhibited enhanced ROS accumulation and pronounced photobleaching. These results indicate that qE protects PSII by dissipating excess excitation energy, whereas PGR5 provides broader photoprotection by maintaining PSI-associated electron transport in addition to supporting qE induction.

**Highlight:** Submergence-induced CO_2_ limitation enhances qE-dependent energy dissipation, while PGR5 provides broader photoprotection by supporting qE and maintaining PSI-associated electron transport.

## Introduction

CO_2_ is indispensable for photosynthesis as the primary substrate for carbon fixation, making its availability a major factor limiting photosynthetic performance and plant growth. Photosynthetic organisms have evolved diverse physiological, biochemical, and morphological adaptations to cope with limited CO_2_ availability, particularly in aquatic environments where CO_2_ diffusion is strongly constrained.

Many algae actively take up inorganic carbon and concentrate it within chloroplasts, enabling efficient photosynthesis under CO_2_-limited aquatic conditions (Badger *et al*., 1980; Badger and Price, 1992). In vascular plants, some aquatic species employ Crassulacean acid metabolism (CAM) to cope with limited CO_2_ availability underwater (Keeley, 1998), although CAM is generally associated with adaptation to arid terrestrial environments through improved water-use efficiency (Osmond, 1978). These aquatic CAM plants take up inorganic carbon at night and store it as organic acids, mainly malate, and release CO_2_ during the day for refixation through the Calvin–Benson–Bassham (CBB) cycle, thereby supporting photosynthesis under CO_2_-limited aquatic conditions (Keeley, 1998). In addition, many aquatic plants exhibit morphological adaptations, such as reduced stomata and thin cuticles, allowing direct CO_2_ uptake across the leaf surface, and some develop chloroplasts in epidermal cells, potentially facilitating photosynthesis under submerged conditions (Koga *et al*., 2024). Amphibious plants such as *Rorippa aquatica* exhibit pronounced phenotypic plasticity in response to submergence, including alterations in leaf morphology and stomatal development (Ikematsu *et al*., 2023). More recently, submergence was shown to induce chloroplast differentiation in leaf epidermal cells, potentially enhancing photosynthetic performance underwater (Sidhiq *et al*., 2026).

In contrast, most terrestrial plants lack physiological and morphological adaptations for efficient CO_2_ acquisition underwater and are therefore less capable of maintaining photosynthesis under CO_2_ limitation during submergence. Upon complete submergence, direct gas exchange with the atmosphere ceases, and the slow diffusion of gases in water limits the supply of CO_2_ to leaves (Mommer and Visser, 2005). As a result, CO_2_-limited carbon assimilation can become insufficient to utilize the absorbed light energy, leading to excess excitation energy. This excess energy can over-reduce the photosynthetic electron transport chain, resulting in the generation of reactive oxygen species (ROS) and causing photodamage (Murata *et al*., 2007; D’Alessandro *et al*., 2020). Both photosystem II (PSII) and photosystem I (PSI) are susceptible to such damage, with PSI photoinhibition being particularly detrimental due to its slow recovery (Degen *et al*., 2023; Sonoike, 2025). However, the extent to which photodamage occurs in terrestrial plants under submergence remains poorly understood.

Several mechanisms function to protect the photosynthetic apparatus from photoinhibition and photodamage. To prevent overexcitation of PSII, non-photochemical quenching (NPQ) dissipates excess excitation energy as heat within the PSII antenna, particularly light-harvesting complex II (LHCII) (Ruban, 2016). The rapidly inducible energy-dependent component of NPQ (qE) is triggered by formation of a trans-thylakoid ΔpH and the resulting acidification of the thylakoid lumen, and involves components such as the xanthophyll cycle, which converts violaxanthin to zeaxanthin, and the PSBS protein, which senses lumen acidification through protonation and promotes qE (Niyogi *et al*., 1998; Li *et al*., 2000, 2004). In addition, a mechanism known as photosynthetic control at the cytochrome *b_6_f* complex regulates electron flow from the plastoquinone (PQ) pool to PSI (Degen and Johnson, 2024). Under conditions of lumen acidification, the oxidation of plastoquinol by cytochrome *b_6_f* is slowed, thereby restricting electron transfer to PSI and maintaining PSI in a more oxidized state. Furthermore, cyclic electron flow (CEF) around PSI contributes to photoprotection by redirecting electrons from ferredoxin back to the PQ pool. This process generates a trans-thylakoid ΔpH without net NADPH production, thereby promoting NPQ induction and photosynthetic control at the cytochrome *b*_6_*f* complex. Together, these mechanisms help maintain PSI in an oxidized state and limit ROS production associated with excessive reduction of the PSI acceptor side (Chaux *et al*., 2015; Yamori and Shikanai, 2016). In angiosperms, PROTON GRADIENT REGULATION 5 (PGR5) plays a critical role in the generation of ΔpH and the protection of PSI, reportedly in association with CEF, although its precise molecular role in CEF remains under debate (Munekage *et al*., 2002; Nandha *et al*., 2007; Maekawa *et al*., 2024).

Despite these insights, the mechanisms underlying photoprotection under submergence, where gas exchange is severely restricted, remain poorly understood. In this study, we investigated the contributions of qE-dependent NPQ and PGR5-dependent regulation of photosynthetic electron transport to photoprotection under submergence. We utilized *Arabidopsis thaliana* mutants defective in qE-related components, namely *npq1-2*, deficient in violaxanthin de-epoxidase (VDE) (Niyogi *et al*., 1998), and *npq4-1*, lacking PSBS (Li *et al*., 2000), as well as two independent PGR5-deficient mutants (*pgr5-1* and *pgr5-2*) (Munekage *et al*., 2002; Yamamoto and Shikanai, 2019). Using these lines, we performed chlorophyll (Chl) fluorescence analysis, ROS detection, and growth assays under submerged conditions to clarify the roles of qE-dependent NPQ and PGR5 in mitigating photodamage underwater.

## Materials and methods

### Plant materials and growth conditions

*Arabidopsis thaliana* Columbia-0 was used as the wild type. The *npq1-2* (Niyogi et al., 1998), *npq4-1* (Li et al., 2000), *pgr5-1* (Munekage et al., 2002), and *pgr5-2* (Yamamoto and Shikanai, 2019) mutants were used in this study. Seeds were surface-sterilized, washed with deionized water, and stratified in darkness at 4°C for 3–5 d. Plants were grown on half-strength Murashige and Skoog medium solidified with agar (pH 5.7, adjusted with KOH) at 23°C under continuous white light (∼90 μmol photons m^−2^ s^−1^).

### NPQ induction under different actinic light intensities

Pulse-amplitude-modulated (PAM) Chl fluorescence was measured using an IMAGING-PAM MAXI fluorometer (Walz, Effeltrich, Germany) and analyzed using ImagingWin software (Walz). The measuring light was approximately 0.2 μmol photons m^−2^ s^−1^ at a frequency of 2 Hz, and the saturating pulse was approximately 3400 μmol photons m^−2^ s^−1^ for 720 ms. The measuring light, actinic light, and saturating pulse were provided by the same blue LEDs with a peak wavelength of 450 nm.

For analyses of NPQ induction at different actinic light intensities, 21-d-old plants were dark-adapted for 20 min, after which the minimum fluorescence yield (*F_o_*) was obtained under the measuring light and then the maximum fluorescence yield (*F_m_*) was determined during the application of a saturating pulse. Plants were then illuminated with actinic light at 212, 352, 732, or 1115 μmol photons m^−2^ s^−1^ for 10 min. Fluorescence yields before and during the application of a saturating pulse, designated as *F* and *F_m_*′, respectively, were recorded every 30 s during actinic illumination.

*NPQ* and Φ*_NPQ_* were calculated from these fluorescence yields as follows (Maxwell and Johnson, 2000; Guadagno *et al*., 2010):

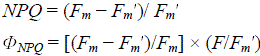

### PAM Chl fluorescence measurements under N_2_ and CO_2_ conditions

Twenty-one-day-old plants were placed in a transparent chamber, and the air inside the chamber was replaced with N_2_ gas by flushing the chamber sufficiently with N_2_. The chamber was then sealed to prevent gas exchange with the atmosphere. For the CO_2_ treatment, N_2_ and CO_2_ gases were mixed using an RK1200M gas mixer (KOFLOC, Japan) to obtain a gas mixture containing 1% CO_2_, which was introduced into the chamber in the same manner. After gas replacement, the chamber was sealed, and Chl fluorescence was measured using the IMAGING-PAM MAXI fluorometer while the plants remained enclosed in the chamber. Plants under atmospheric air were used as controls.

Chl fluorescence yields (*F_o_*, *F_m_*, *F*, and *F_m_*′) were measured as described earlier, using actinic light at 212 μmol photons m^−2^ s^−1^ for 10 min. Minimum fluorescence under actinic illumination (*F_o_*′) was calculated according to (Oxborough and Baker, 1997) as follows:

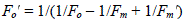

From these fluorescence parameters, the effective quantum yield of PSII (Φ*_PSII_*), quantum yield of non-regulated energy dissipation (Φ*_C_*), and photochemical quenching coefficient (*q_P_*) were calculated, in addition to Φ*_NPQ_*, as follows (Maxwell and Johnson, 2000; Guadagno *et al*., 2010):

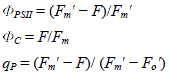

### PAM Chl fluorescence measurements under submergence

Leaves were excised from 21-d-old plants at the petiole and vacuum-infiltrated with buffer containing 50 mM HEPES-KOH (pH 7.0), 150 mM sorbitol, and NaHCO_3_ at the indicated concentrations. The infiltrated leaves were then submerged in the same buffer, and Chl fluorescence was measured using the IMAGING-PAM MAXI fluorometer with actinic light at 212 μmol photons m^−2^ s^−1^ for 10 min. Chl fluorescence parameters were calculated as described earlier. For comparison of wild-type and mutant plants, excised leaves without vacuum infiltration were also analyzed in atmospheric air as controls.

For measurements using intact plants, 21-d-old plants on the agar medium were maintained in atmospheric air or completely submerged in deionized water.

For comparison of wild type, *pgr5-1*, and *pgr5-2*, 7-d-old seedlings were maintained in atmospheric air or completely submerged in deionized water, and Chl fluorescence was measured using actinic light at 157 μmol photons m^−2^ s^−1^ for 10 min.

### Analysis of PSII photoinhibition

For analysis of PSII photoinhibition, 7-d-old seedlings were illuminated in air or while completely submerged in 50 mM HEPES-KOH (pH 7.0) under white LED light at approximately 100 μmol photons m^−2^ s^−1^ for the indicated periods. Seedlings submerged in the same solution and maintained in darkness for 4 h were used as dark controls. Where indicated, 10 mM NaHCO_3_ was included in the submergence solution. Following these treatments, seedlings were dark-adapted for 20 min, and *F_o_* and *F_m_* were measured using the IMAGING-PAM MAXI fluorometer. The maximum quantum yield of PSII (*F_v_*/*F_m_*) was calculated as follows:

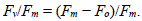

### Fast Chl fluorescence transients and modulated infrared light reflection

Fast Chl fluorescence transients (OJIP transients) and modulated 820-nm reflection (MR) were measured using an M-PEA-2 analyzer with M-PEA Plus software (Hansatech Instruments, King’s Lynn, UK). Seven-day-old seedlings were illuminated at 100 μmol photons m^−2^ s^−1^ for 3 h either in air or under submergence, followed by a 20-min dark adaptation. For each measurement, multiple cotyledons were placed side by side in a leaf clip to completely cover the measurement window. Samples were then exposed to 625-nm excitation light at 5000 μmol photons m^−2^ s^−1^ and modulated infrared light (820 nm) for 5 s, and prompt fluorescence and MR signals were recorded simultaneously on a logarithmic timescale.

JIP-test parameters were calculated from the OJIP transients according to Strasser *et al*. (2010). *F_o_* was automatically determined from the OJIP transient using the M-PEA Plus software, while *F_j_* and *F_i_* were fluorescence at 2 and 30 ms, respectively, and *F_m_* was the maximal fluorescence at the peak of the OJIP transient. These fluorescence yields were used to calculate following parameters: φ*_Po_* = (*F_m_* − *F_o_*) / *F_m_*, ψ*_Eo_* = (*F_m_*− *F_j_*) / (*F_m_*− *F_o_*), φ*_Eo_* = (*F_m_*− *F_j_*) / *F_m_*, δ*_Ro_* = (*F_m_* − *F_i_*) / (*F_m_* − *F_j_*), and φ*_Ro_* = (*F_m_* − *F_i_*) / *F_m_*. The MR value at 0.7 ms, corresponding to the first reliable MR signal, was defined as *MR_0_*, and MR was expressed as the dimensionless ratio *MR*/*MR_0_* (Strasser *et al*., 2010). *V_ox_*, defined as the slope of the fast descending phase of the *MR* kinetics (Todorenko *et al*., 2019), was calculated as the absolute value of the slope of *MR*/*MR_0_* against time between 0.7 and 2 ms.

### Detection of superoxide by NBT staining

Seven-day-old seedlings were vacuum-infiltrated under dim green light with a staining solution containing 0.1% NBT, 50 mM HEPES-KOH (pH 7.0), and 150 mM sorbitol, with or without 10 mM sodium azide (NaN_3_). The infiltrated seedlings were then immersed in staining solution of the same composition and illuminated at 100 μmol photons m⁻² s⁻¹ for 15 min. Immediately after illumination, the seedlings were thoroughly washed with a large volume of deionized water to terminate the staining reaction. Stained seedlings were then cleared in acetic acid:glycerol:ethanol (1:1:3, v/v/v) at 95°C and imaged using a stereomicroscope (MZ 16FA; Leica) equipped with a color CCD camera (VB-7010; Keyence).

For quantification of NBT staining, the cotyledons and true leaves were manually selected along their outlines using Adobe Photoshop, and regions outside the selected leaf tissues were excluded from the images prior to analysis. The processed images were analyzed using Fiji (Schindelin *et al*., 2012). NBT-stained areas were identified using the Color Threshold function in the RGB color space, with threshold ranges of 0–170 for red and 0–255 for both green and blue. The total area of the cotyledons and true leaves was determined from the same images using a red threshold range of 0–254, with the green and blue ranges maintained at 0–255. The same threshold settings were applied to all images. NBT staining was quantified as the percentage of the NBT-stained area relative to the total area of the cotyledons and true leaves.

### Prolonged illumination under submergence

Seven-day-old seedlings were completely submerged and illuminated at 100 μmol photons m⁻² s⁻¹ for 8 or 25 h. The submergence solution was then removed, and seedlings were allowed to recover in air under the same light intensity for 68 or 51 h, respectively. Seedlings were subsequently examined using a stereomicroscope (MZ 16FA; Leica) equipped with a color CCD camera (VB-7010; Keyence).

### Statistical analysis

For statistical analysis, multiple comparisons were conducted using one-way ANOVA and Tukey’s honestly significant difference (HSD) post hoc test with the ‘aov’, ‘glht’, and ‘cld’ functions from the ‘multcomp’ R package in R version 4.5.2 (Hothorn *et al*., 2008; R Core Team, 2025).

## Results

### CO_2_ elimination enhances NPQ

When *A. thaliana* leaves in atmospheric air were illuminated with moderate intensities of actinic light (212 and 352 μmol photons m^-2^ s^-1^) after dark adaptation, the level of the *NPQ* parameter rapidly increased and then slightly decreased within the first 2 min followed by a slow continuous increase (Fig. S1A). Similar to *NPQ*, the quantum yield of NPQ (Φ*_NPQ_*) showed an oscillation during the initial phase of the light response (Fig. S1B). However, under increased actinic light intensity, the transient oscillations of *NPQ* and Φ*_NPQ_* were masked by the stronger overall induction of these parameters, as observed previously (Kalituho *et al*., 2007).

It has been suggested that the transient oscillation of NPQ during the early phase of light induction is associated with processes downstream of PSI (Finazzi *et al*., 2004; Joliot and Alric, 2013). To test whether CO_2_ availability affects the Φ*_NPQ_* transient under our conditions, we enclosed wild-type *A. thaliana* plants in 100% N_2_ gas and determined Φ*_NPQ_* levels (Fig. 1A). Unlike plants in atmospheric air, those exposed to N_2_ gas showed a continuous increase in Φ*_NPQ_* after the initial rapid rise, resulting in substantially higher Φ*_NPQ_* levels than those in the atmospheric air. The increased Φ*_NPQ_* in N_2_-treated plants was accompanied by little change in Φ*_C_* (Fig. 1B) and a strong decrease in Φ*_PSII_* (Fig. 1C). The coefficient of photochemical quenching (*q_P_*), which nonlinearly reflects the redox status of the primary electron acceptor (Q_A_) of PSII (Baker, 2008), decreased under N_2_ conditions in parallel with Φ*_PSII_* (Fig. 1D), suggesting that the decrease in Φ*_PSII_* is largely associated with increased reduction of Q_A_ and the PSII acceptor side. However, the addition of 1% CO_2_ to the N_2_ gas increased Φ*_PSII_* and *q_P_* to levels even higher than those in atmospheric air, while suppressing Φ*_NPQ_*. These data indicate that CO_2_ limitation is the primary cause of decreased photochemical electron transport and enhanced NPQ under N_2_ conditions.

**Fig. 1.**
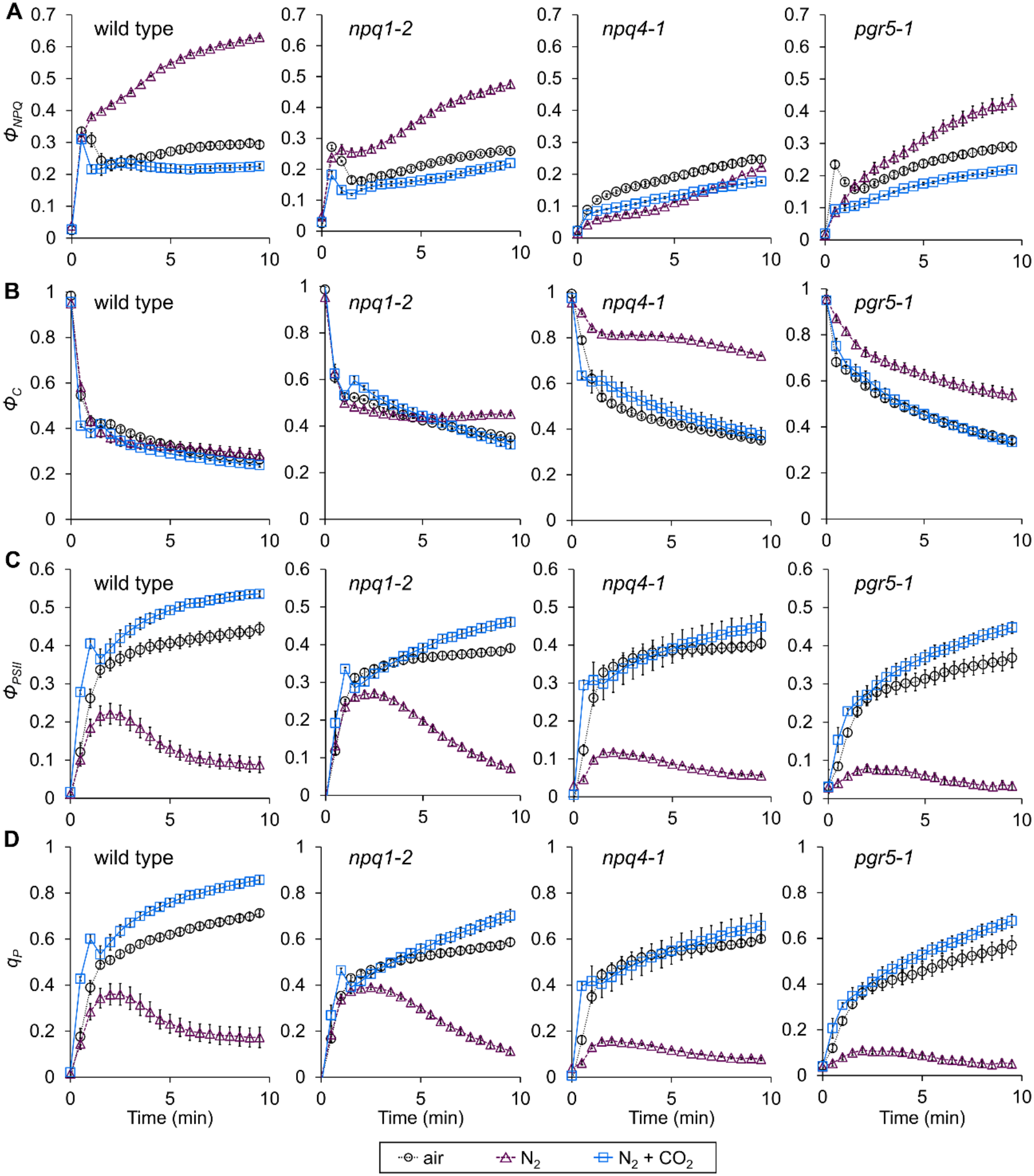
Chlorophyll fluorescence parameters in wild-type and mutant plants under atmospheric air, N_2_, and CO_2_-supplemented N_2_. Kinetics of (A) *Φ_NPQ_*, (B) *Φ_C_*, (C) *Φ_PSII_*, and (D) *q_P_* in 21-d-old wild-type, *npq1-2*, *npq4-1*, and *pgr5-1* plants in atmospheric air (air), under 100% N_2_ (N_2_), or under N_2_ supplemented with 1% CO_2_ (N_2_ + CO_2_). Dark-adapted plants were illuminated with actinic light at 212 μmol photons m^−2^ s^−1^ for 10 min. Data are means ± SE from 4 (air) and 3 (N_2_ and N_2_ + CO_2_) independent plants.

To assess the involvement of qE-related components and PGR5 in the photosynthetic responses to CO_2_ limitation, we analyzed Chl fluorescence parameters in *npq1-2* (Niyogi *et al*., 1998), *npq4-1* (Li *et al*., 2000), and *pgr5-1* (Munekage *et al*., 2002), which are mutants defective in genes encoding VDE, PSBS, and PGR5, respectively (Fig. 1). All three mutants showed weaker Φ*_NPQ_* development under N_2_ conditions than the wild type, with *npq4-1* showing the strongest attenuation of Φ*_NPQ_*, demonstrating the contributions of qE-related components and PGR5 to NPQ development in response to CO_2_ elimination, consistent with a previous report (Munekage *et al*., 2002). The *npq1-2*, and particularly *npq4-1* and *pgr5-1* mutants, showed enhanced Φ*_C_* under N_2_ conditions compared with the wild type, indicating that excess excitation energy under CO_2_ limitation is less effectively dissipated through regulated NPQ in these mutants.

### CO_2_ limitation during submergence enhances NPQ

For most terrestrial vascular plants, submergence severely restricts gas exchange between leaves and the surrounding environment because gases diffuse much more slowly in water than in air (Mommer and Visser, 2005). Similar to plants exposed to 100% N_2_ gas, *A. thaliana* wild-type plants entirely submerged in water showed increased Φ*_NPQ_*, accompanied by substantially decreased Φ*_PSII_* and *q_P_* and little change in Φ*_C_*, compared with plants in atmospheric air (Fig. S2). The increase in Φ*_NPQ_* under submergence was attenuated in *npq1-2* and almost completely abolished in *npq4-1*. In *pgr5-1*, the increase was more strongly attenuated than in *npq1-2* but remained evident, particularly during the later phase of actinic illumination. The reduced Φ*_NPQ_* in *npq4-1* and *pgr5-1* was accompanied by increased Φ*_C_*, similar to the responses observed under N_2_ conditions (Fig. 1). Thus, submergence induced photosynthetic responses resembling those caused by restricted CO_2_ availability in air.

To determine whether the increased Φ*_NPQ_* during submergence was caused by CO_2_ limitation, we examined the effect of bicarbonate supplementation. For these experiments, leaves excised from wild-type plants were vacuum-infiltrated with buffer containing different concentrations of NaHCO_3_ and submerged in the same solutions. NaHCO_3_ decreased Φ*_NPQ_* in a concentration-dependent manner (Fig. 2). In particular, leaves treated with 6.25 mM and 12.5 mM NaHCO_3_ showed Φ*_NPQ_* kinetics similar to those in atmospheric air. These results indicate that limited CO_2_ availability is primarily responsible for the enhancement of NPQ under submergence. Based on these results, 10 mM NaHCO_3_ was used as a CO_2_ source in subsequent submergence experiments.

**Fig. 2.**
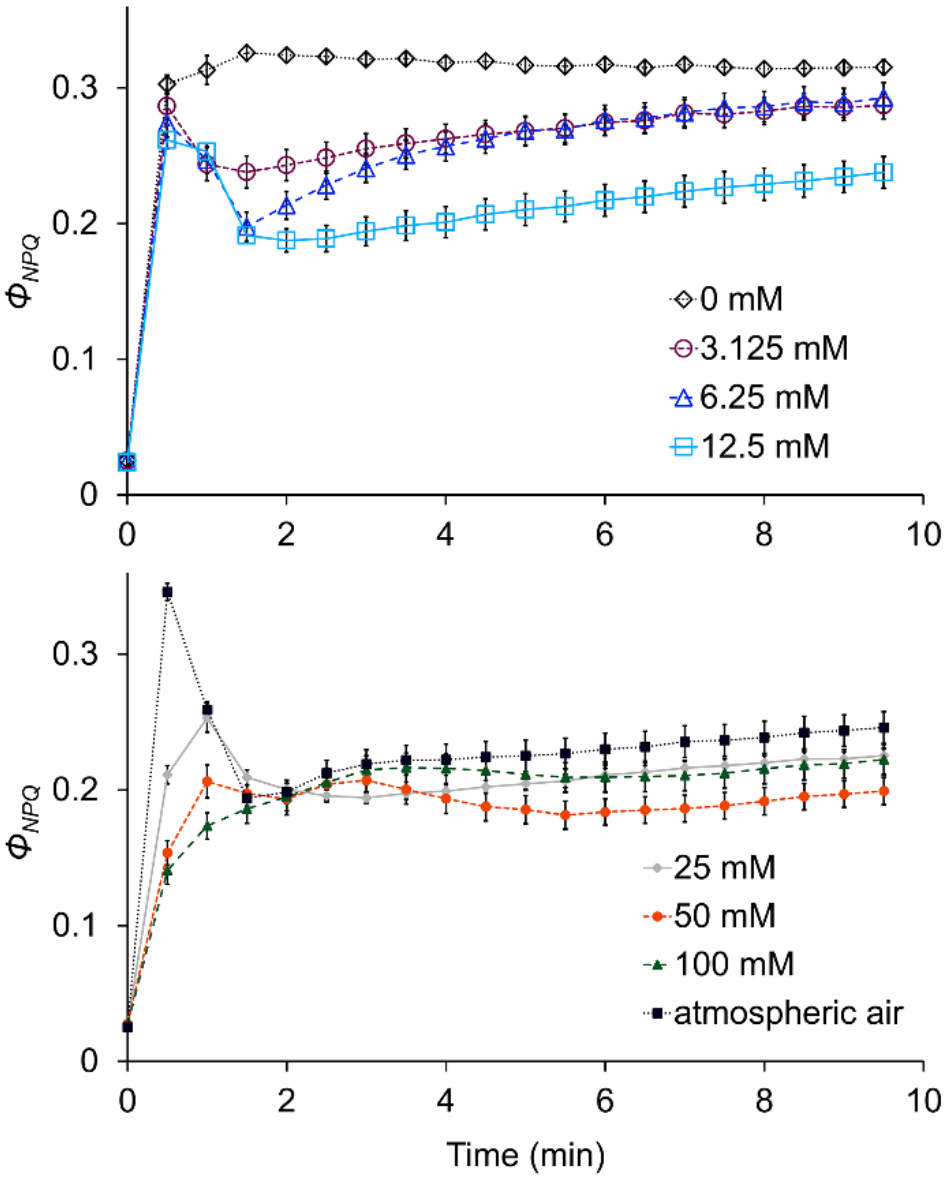
Effects of bicarbonate concentration on NPQ induction under submergence. Kinetics of *Φ_NPQ_* in leaves excised from 21-d-old wild-type plants, vacuum-infiltrated with buffer containing 0, 3.125, 6.25, 12.5, 25, 50, or 100 mM NaHCO_3_, and submerged in the same buffer. Excised leaves without vacuum infiltration were also analyzed in atmospheric air for comparison. Dark-adapted leaves were illuminated with actinic light at 212 μmol photons m^−2^ s^−1^. Data are presented as means ± SE (n = 3 independent plants).

We next examined the effects of NaHCO_3_ supplementation on Chl fluorescence parameters in wild-type and mutant leaves under submergence. In wild-type leaves, NaHCO_3_ decreased Φ*_NPQ_* and increased Φ*_PSII_* and *q_P_*, with little effect on Φ*_C_* (Fig. 3). These responses were similar to those observed upon CO_2_ supplementation under N_2_ (Fig. 1), further supporting the importance of CO_2_ availability in maintaining photosynthetic electron transport. In *npq1-2*, NaHCO_3_ similarly restored Φ*_NPQ_*, Φ*_PSII_*, and *q_P_*, toward the levels observed in atmospheric air. In *npq4-1*, Φ*_NPQ_* differed little between atmospheric-air and submerged conditions and was therefore also essentially unaffected by NaHCO_3_ supplementation. By contrast, NaHCO_3_ increased Φ*_PSII_* and *q_P_* and decreased Φ*_C_* in submerged *npq4-1* leaves. In *pgr5-1*, NaHCO_3_ also decreased Φ*_NPQ_* and increased Φ*_PSII_* and *q_P_*. Φ*_PSII_* and *q_P_* in NaHCO_3_-treated *pgr5-1* leaves exceeded those observed in atmospheric air.

**Fig. 3.**
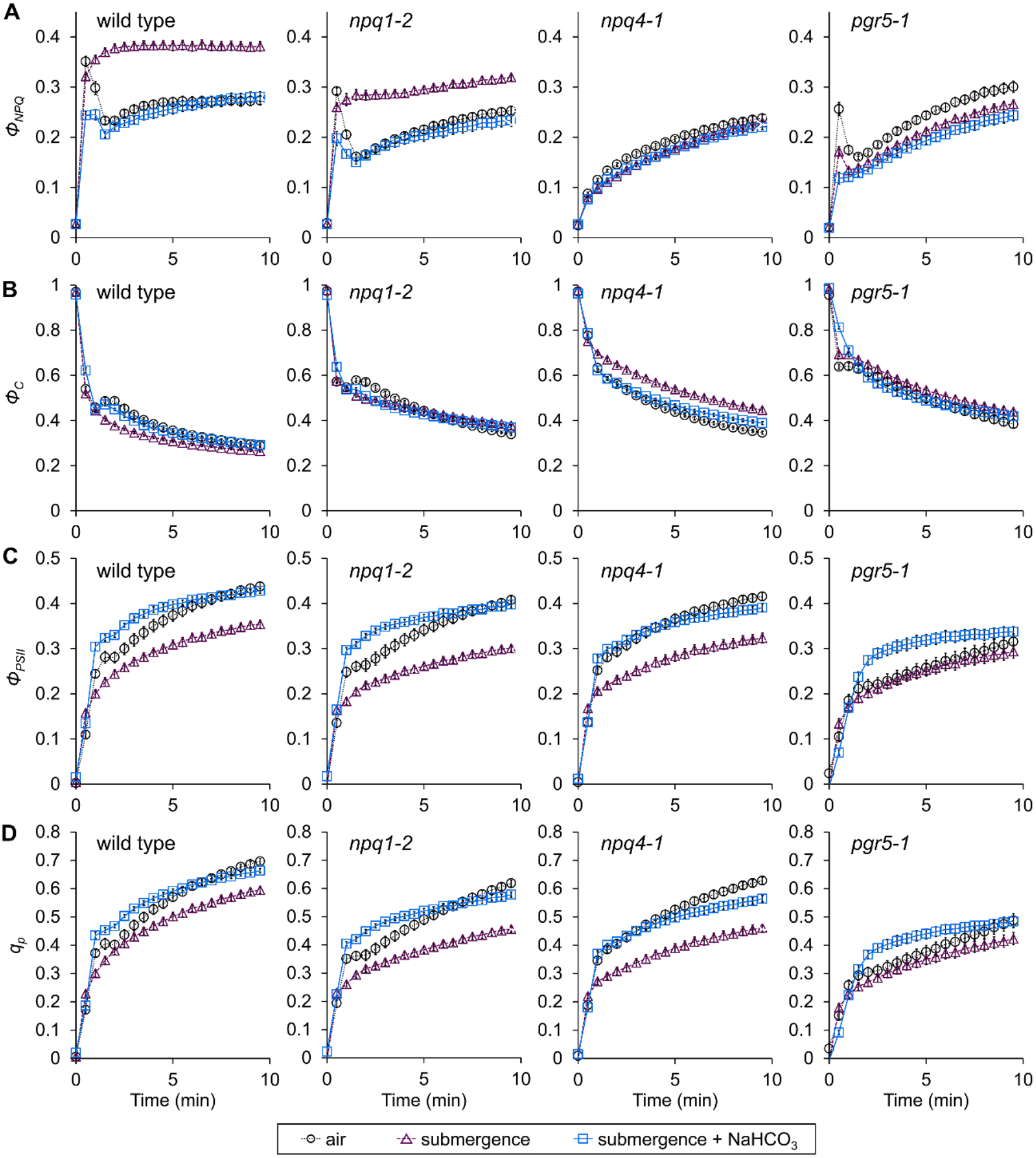
Chlorophyll fluorescence parameters in wild-type and mutant leaves under submergence with or without NaHCO_3_. Kinetics of (A) *Φ_NPQ_*, (B) *Φ_C_*, (C) *Φ_PSII_*, and (D) *q_P_* in leaves excised from 21-d-old wild-type, *npq1-2*, *npq4-1*, and *pgr5-1* plants. For submergence treatments, excised leaves were submerged in buffer without NaHCO3 (submergence) or with 10 mM NaHCO_3_ (submergence + NaHCO_3_) after vacuum infiltration. Excised leaves without vacuum infiltration were analyzed in atmospheric air as controls. Dark-adapted leaves were illuminated with actinic light at 212 μmol photons m^−2^ s^−1^. Data are presented as means ± SE (n = 3 independent plants).

### qE-related components and PGR5 protect PSII against photoinhibition under submergence

To examine the role of NPQ and PGR5 in photoprotection during submergence of *A. thaliana*, light-induced decreases in *F_v_*/*F_m_* were examined as a measure of PSII photoinhibition (Murchie and Lawson, 2013) in cotyledons of 7-d-old seedlings of the wild type, *npq1-2*, *npq4-1*, and *pgr5-1*. Submerged seedlings were illuminated with ∼100 μmol photons m^-2^ s^-1^ white light for several hours, followed by dark incubation for 20 min to determine *F_v_*/*F_m_* levels. As controls, 7-d-old seedlings were illuminated with the same light in atmospheric air or kept submerged in the dark for 4 h. In all genotypes, these control treatments did not notably decrease *F_v_*/*F_m_*, although *pgr5-1* consistently showed slightly lower *F_v_*/*F_m_* than the wild type (Fig. S3). By contrast, illumination of submerged plants gradually decreased *F_v_*/*F_m_* in all lines, indicating the progressive development of PSII photoinhibition under submergence (Fig. 4A). The *pgr5-1* mutant showed the strongest decrease in *F_v_*/*F_m_*, followed by *npq4-1*, *npq1-2*, and the wild type. To assess whether the photoinhibition observed in submerged plants was attributable to CO_2_ limitation, we supplemented submerged plants with 10 mM NaHCO_3_ and illuminated them for 2 h, followed by a 20-min dark adaptation. NaHCO_3_ supplementation partially attenuated the decrease in *F*_v_/*F*_m_ in submerged *npq4-1* and *pgr5-1*, but not in the wild type or *npq1-2* (Fig. 4B). These data suggest that the enhanced photoinhibition in submerged *npq4-1* and *pgr5-1* is at least partially attributable to CO_2_ limitation.

**Fig. 4.**
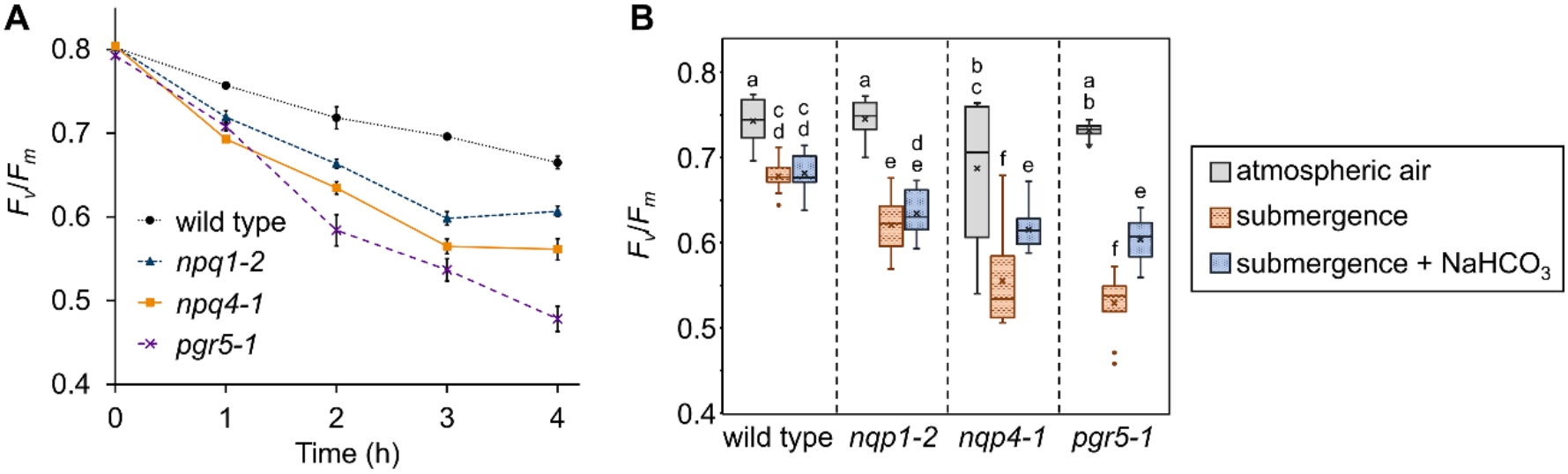
PSII photoinhibition in wild-type and mutant seedlings during illumination under submergence. (A) Changes in *F_v_*/*F_m_* in 7-d-old wild-type, *npq1-2*, *npq4-1*, and *pgr5-1* seedlings upon illumination (100 μmol photons m^−2^ s^−1^) under submergence for up to 4 h. Following illumination, seedlings were dark-adapted for 20 min before *F_v_*/*F_m_* was measured. Data are means ± SE (n = 6 independent seedlings). (B) *F_v_*/*F_m_* in 7-d-old wild-type, *npq1-2*, *npq4-1*, and *pgr5-1* seedlings after illumination for 2 h in atmospheric air or under submergence in buffer without or with 10 mM NaHCO_3_. Boxes indicate the interquartile range, horizontal lines indicate medians, crosses indicate means, whiskers extend to the minimum and maximum values within 1.5 times the interquartile range, and points indicate outliers (n = 12 independent seedlings). Different letters in (B) indicate significant differences among all genotype × treatment combinations according to Tukey’s HSD test (P < 0.05).

### qE-related components and PGR5 protect photosynthetic electron transport under submergence

To further examine the effect of illumination on the photosynthetic apparatus of submerged *A. thaliana*, we analyzed Chl *a* fluorescence transients (OJIP transients) (Stirbet and Govindjee, 2012) in cotyledons of 7-d-old seedlings that had been illuminated for 3 h under submergence and subsequently dark-adapted for 20 min. As a control, the OJIP transients were determined in seedlings illuminated in atmospheric air for 3 h and subsequently subject to the same dark treatment. Under the control condition, all genotypes showed similar fluorescence transients characterized by two major intermediate steps, J and I, between the origin (O) and the peak (P) (Fig. 5A). The initial O-J phase reflects rapid reduction of the PSII acceptor side, whereas the subsequent J-I-P phase reflects sequential reduction of the PQ pool and electron carriers beyond the PQ pool (Stirbet and Govindjee, 2012). In wild type cotyledons, no substantial difference was observed in the OJIP transient between submerged and control conditions. By contrast, *npq1-2*, *npq4-1*, and *pgr5-1* showed increased fluorescence during the O-J and J-I phases after illumination under submergence, with the transient of *pgr5-1* being most strongly affected, indicating impaired electron transfer downstream of Q_A_ in these mutants.

**Fig. 5.**
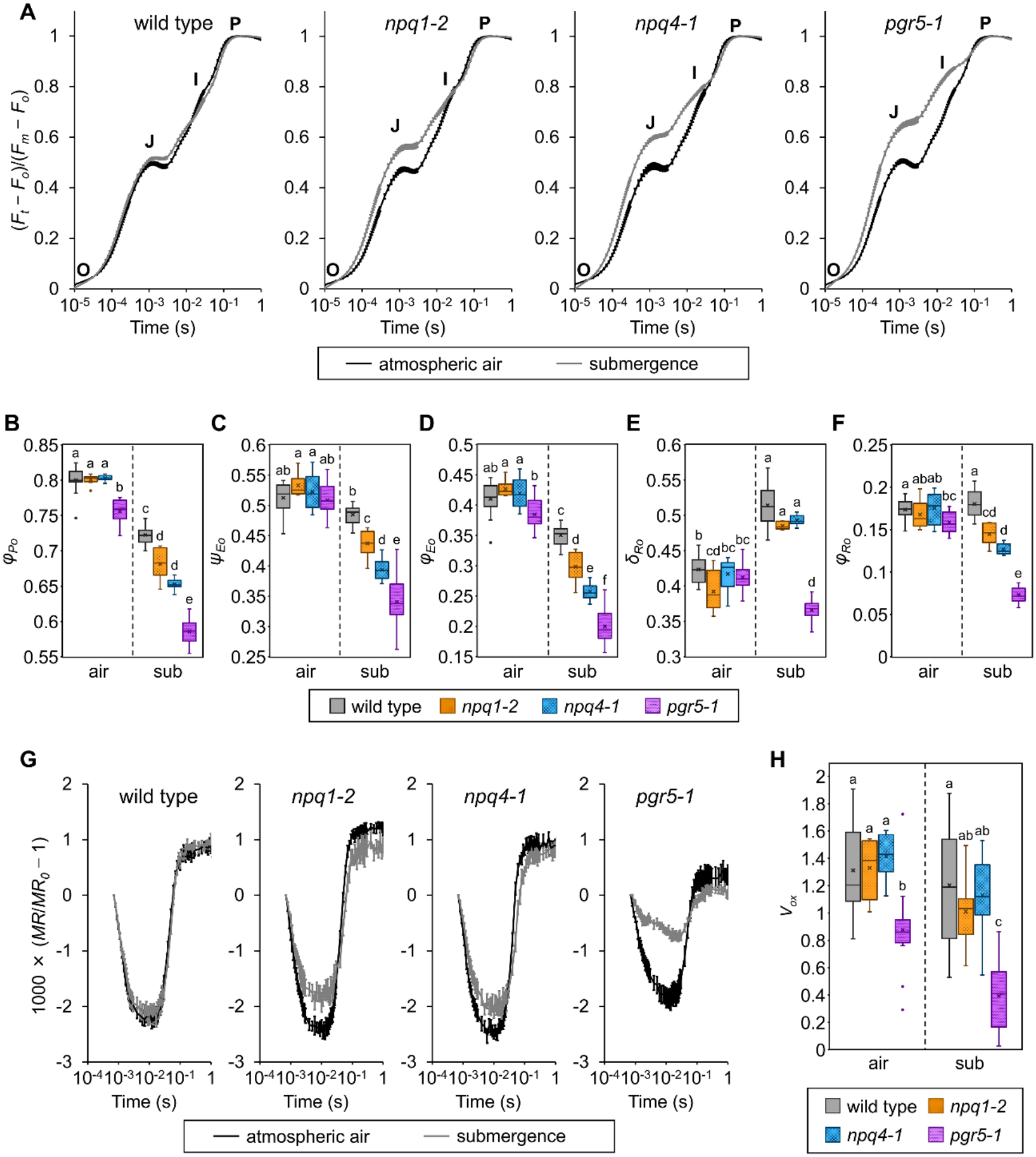
Effects of submergence on fast photosynthetic electron transport processes in wild-type and mutant seedlings. 7-d-old wild-type, *npq1-2*, *npq4-1*, and *pgr5-1* seedlings were illuminated for 3 h in atmospheric air (air) or under submergence (sub) and then dark-adapted for 20 min before measurement. (A) Prompt chlorophyll fluorescence transients. Variable fluorescence was normalized as (*F_t_* − *F_o_*)/(*F_m_* − *F_o_*), where *F_t_* is the fluorescence yield at time *t*, and *F_o_* and *F_m_* are the minimum and maximum fluorescence yields, respectively. Data are presented as means ± SE. O, J, I, and P indicate the characteristic phases of the fluorescence transient. (B–F) Parameters derived from the fluorescence transients: (B) φ*_Po_*, (C) ψ*_Eo_*, (D) φ*_Eo_*, (E) δ*_Ro_*, and (F) φ*_Ro_*. (G) Kinetics of modulated 820-nm reflection (MR). MR signals were normalized to the value at 0.7 ms (*MR_0_*) and are presented as 1000 × (*MR*/*MR_0_* − 1). Data are means ± SE. (H) Initial rate of the fast decrease in *MR*/*MR_0_* (*V_ox_*). In (B–F) and (H), boxes indicate the interquartile range, horizontal lines indicate medians, crosses indicate means, whiskers extend to the minimum and maximum values within 1.5 times the interquartile range, and points indicate outliers. Different letters indicate significant differences among all genotype × treatment combinations within each panel according to Tukey’s HSD test (P < 0.05). Sample sizes for all panels were n = 15 (air) and 15 (sub) for wild type, 8 (air) and 7 (sub) for *npq1-2*, 8 (air) and 10 (sub) for *npq4-1*, and 16 (air) and 19 (sub) for *pgr5-1*.

To further analyze the effects of illumination under submergence on photosynthetic electron transport, energy fluxes were evaluated using the JIP test, which derives parameters reflecting electron transfer from Q_A_ toward PSI electron acceptors from OJIP transients (Strasser *et al*., 2010). The quantum yield of excitation energy trapping in PSII (φ*_Po_*) (Fig. 5B), equivalent to *F_v_*/*F_m_*, decreased after illumination under submergence in the mutants, particularly in *pgr5-1*, consistent with the results shown in Fig. 4. The probability of electron transfer from Q_A_ to downstream electron acceptors (ψ*_Eo_*) and the quantum yield of electron transport from PSII to electron acceptors downstream of Q_A_ (φ*_Eo_*) were similar among genotypes after illumination in air (Fig. 5C, D). After illumination under submergence, *pgr5-1* showed the strongest decrease in ψ*_Eo_* and φ*_Eo_*, followed by *npq1-2* and *npq4-1*. After illumination in air, the probability of electron transfer from the intersystem electron carriers to PSI end acceptors (δ_Ro_) and the quantum yield of electron transport from PSII to PSI end acceptors (φ*_Ro_*) were also similar among genotypes (Fig. 5E, F). After illumination under submergence, *pgr5-1* showed decreased δ*_Ro_*, whereas the wild type, *npq1-2*, and *npq4-1* showed increased δ*_Ro_*. The *pgr5-1* mutant also showed a strong decrease in φ*_Ro_* after illumination under submergence, whereas *npq1-2* and *npq4-1* exhibited intermediate φ*_Ro_* levels between the wild type and *pgr5-1*. Together, these results indicate that illumination under submergence causes persistent impairment of electron transport downstream of Q_A_, with the strongest effects in *pgr5-1*. The decreases in δ*_Ro_* and φ*_Ro_* further indicate pronounced impairment of electron transfer toward PSI acceptors in *pgr5-1*.

### Impairment of PSI function in *pgr5-1* after illumination under submergence

The fast kinetics of modulated 820-nm reflection (MR), which reflect redox transitions of P700 and plastocyanin (Strasser *et al*., 2010), were measured simultaneously with the OJIP transient (Fig. 5G). MR signals were normalized to the value at 0.7 ms (*MR_0_*) and expressed as *MR*/*MR_0_*. The initial steep decrease in *MR*/*MR_0_* reflects rapid oxidation of P700 and plastocyanin by the acceptor side of PSI. *MR*/*MR_0_* reached a minimum at around 10 ms, followed by a strong increase reflecting the re-reduction of oxidized P700^+^ and plastocyanin by electrons arriving from the PQ pool. After illumination in air, wild-type, *npq1-2*, and *npq4-1* cotyledons showed similar *MR*/*MR_0_* kinetics (Fig. 5G). After illumination under submergence, *npq1-2* and *npq4-1*, but not the wild type, showed slight changes in *MR*/*MR_0_* kinetics. The *V_ox_* values, which represent the oxidation rate of P700 and plastocyanin during the rapid phase of the MR kinetics (Todorenko *et al*., 2019), were not notably different among the wild type, *npq1-2*, and *npq4-1*, or between illumination in air and under submergence (Fig. 5H). By contrast, after illumination in air, *pgr5-1* showed a slightly slower decrease in *MR*/*MR_0_* than the wild type and *npq* mutants, indicating altered P700 and plastocyanin redox kinetics in this mutant. Furthermore, the *MR*/*MR_0_* change was strongly attenuated in *pgr5-1* after illumination under submergence, as indicated by a substantially lower *V_ox_* value in this mutant. These data suggest that PSI function remains severely impaired in *pgr5-1* after illumination under submergence.

### Enhanced superoxide accumulation in *pgr5-1* during illumination under submergence

Our photosynthetic analyses indicate that illumination under submergence impairs the photosynthetic apparatus, particularly in mutants defective in qE-related components or PGR5. To assess whether such impairment leads to the generation of reactive oxygen species (ROS), we performed nitroblue tetrazolium (NBT) staining to detect primarily superoxide (O_2_^−^). Reduction of NBT by O_2_^−^ results in blue NBT-diformazan precipitates in tissues (Rao and Davis, 1999). Plants infiltrated with the NBT solution were submerged in the same solution with or without sodium azide (NaN_3_) and illuminated with 100 μmol photons m^-2^ s^-1^ white light for 15 min. After clearing the tissues, blue-stained area relative to total leaf area was quantified. In the presence of NaN_3_, which suppresses enzyme-mediated NBT reduction and thereby increases the specificity of NBT staining for O_2_^−^ (Valentovičová *et al*., 2022), *pgr5-1*, but not *npq1-2* or *npq4-1*, showed enhanced NBT staining compared with the wild type (Fig. 6). In *pgr5-1*, intense staining was observed particularly at the tips of the first and second true leaves. In the absence of NaN_3_, all genotypes showed strong NBT staining, although only *pgr5-1* exhibited a significantly larger stained area than the wild type. Without illumination, all plants showed almost no staining in the presence of NaN_3_ and only faint staining in its absence (Fig. S4), indicating light-dependent O_2_^−^ generation under submergence.

**Fig. 6.**
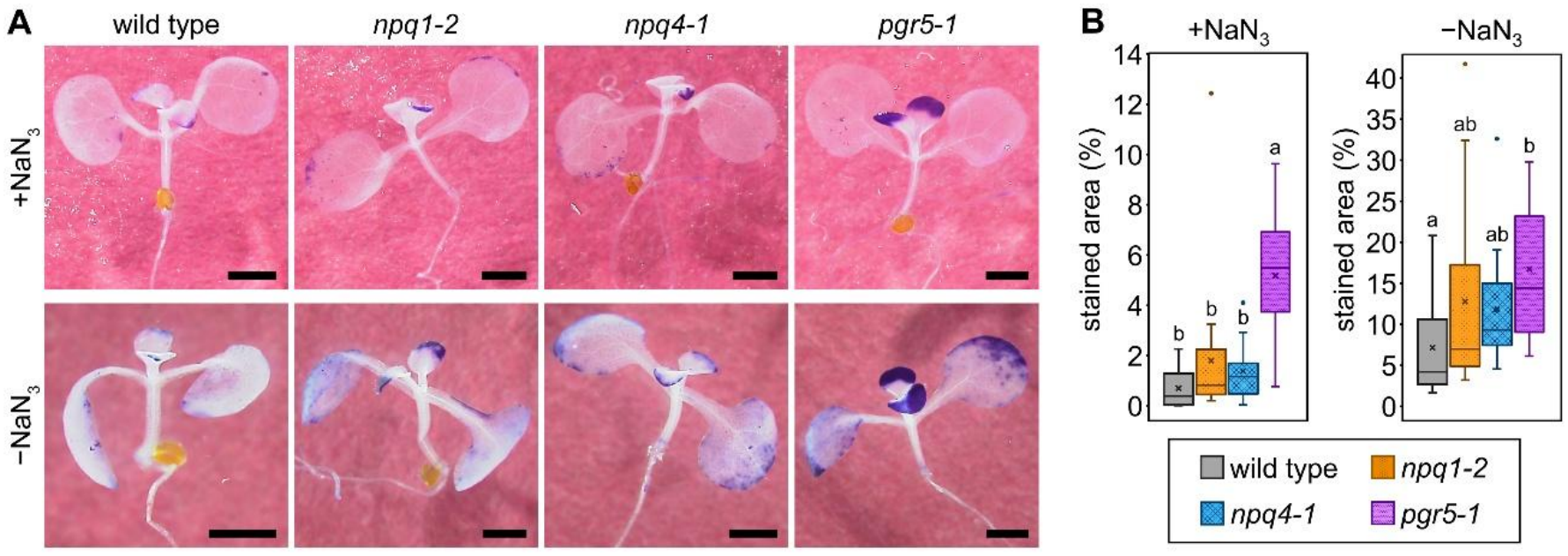
Nitroblue tetrazolium (NBT) staining in wild-type and mutant seedlings during illumination under submergence. 7-d-old wild-type, *npq1-2*, *npq4-1*, and *pgr5-1* seedlings were stained with NBT in the presence or absence of NaN_3_ during illumination (100 μmol photons m^−2^ s^−1^) under submergence. (A) Representative images of NBT-stained seedlings. Scale bar = 1 mm. (B) NBT-stained area expressed as a percentage of the total leaf area. Boxes indicate the interquartile range, horizontal lines indicate medians, crosses indicate means, whiskers extend to the minimum and maximum values within 1.5 times the interquartile range, and points indicate outliers. Different letters indicate significant differences among genotypes within each NaN_3_ condition according to Tukey’s HSD test (P < 0.05). n = 15 seedlings for each genotype and condition.

### Photobleaching of *pgr5-1* after illumination under submergence

To assess whether photoinhibition and ROS generation induced by illumination under submergence lead to persistent leaf damage after the treatment, 7-d-old seedlings were submerged and illuminated with 100 μmol photons m^-2^ s^-1^ white light for 8 h, followed by growth in air under continuous light for 68 h (Fig. 7). Under these conditions, *pgr5-1*, but not the wild type, *npq1-2*, or *npq4-1*, showed bleaching of the cotyledons. When plants were submerged and illuminated for 25 h and then grown in air for 51 h, *npq1-2* and *npq4-1*, but not the wild type, showed bleached sectors in their cotyledons, whereas the cotyledons of *pgr5-1* were entirely photobleached. These data indicate that illumination under submergence causes largely irreversible damage to cotyledon cells, which is most pronounced in *pgr5-1* and to a lesser extent in *npq1-2* and *npq4-1*.

**Fig. 7.**
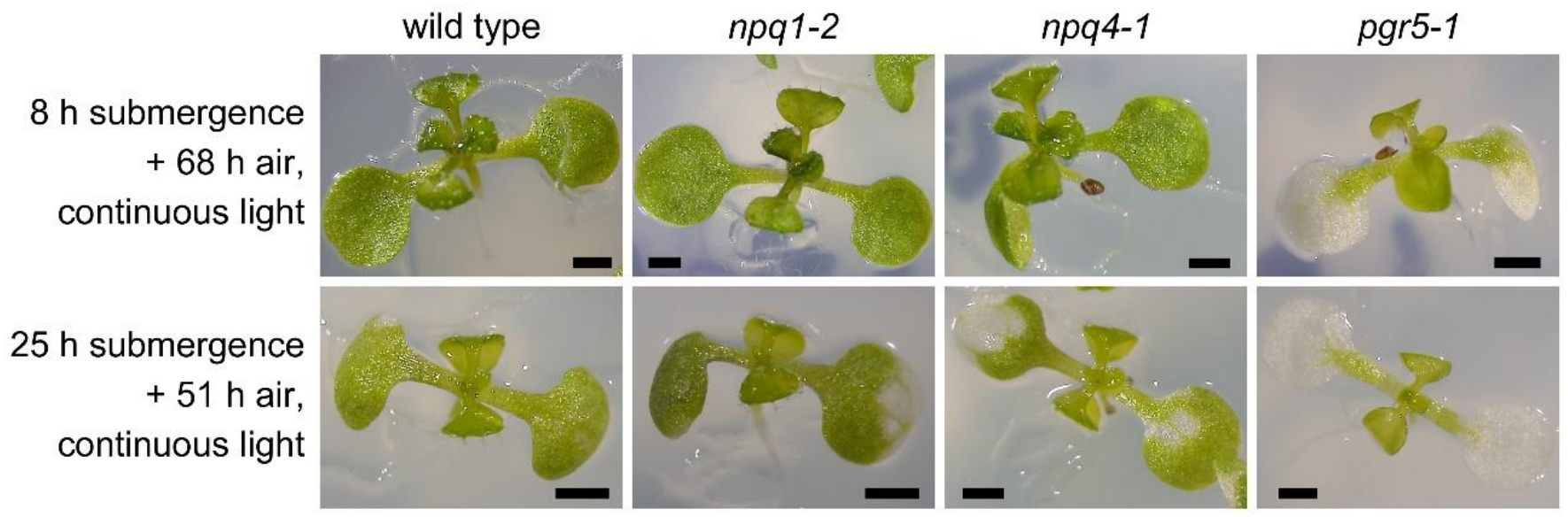
Photobleaching in wild-type and mutant seedlings after prolonged illumination under submergence. 7-d-old wild-type, npq1-2, npq4-1, and pgr5-1 seedlings were illuminated under submergence for 8 h (A) or 25 h (B), followed by incubation in air for 68 h or 51 h, respectively. Seedlings were continuously illuminated at 100 μmol photons m^−2^ s^−1^ throughout the submergence and subsequent incubation in air. Scale bars = 1 mm.

### Enhanced photodamage after illumination under submergence in a weak allele of *PGR5*

Because *pgr5-1* has been reported to carry a second mutation that decreases Chl content (Wada *et al*., 2021), which might contribute to its phenotype under submergence, we compared the weak *PGR5* allele *pgr5-2* (Yamamoto and Shikanai, 2019) with *pgr5-1* and the wild type for their photosynthetic responses to illumination under submergence. The *pgr5-2* mutant showed intermediate levels of Φ*_NPQ_*, Φ*_C_*, and Φ*_PSII_* between the wild type and *pgr5-1* (Fig. 8A-C and Fig. S5A). OJIP and MR analyses revealed that *pgr5-2* exhibited impairment of PSII and PSI functions that was comparable to or slightly weaker than that observed in *pgr5-1* (Fig. 8D-I and Fig. S5B). Furthermore, *pgr5-2* showed enhanced NBT staining compared with the wild type regardless of the presence or absence of NaN_3_ (Fig. 8J and Fig. S6). Finally, similar to *pgr5-1*, *pgr5-2* showed photobleaching of the cotyledons after illumination under submergence (Fig. 8K). Together, these results support the conclusion that impaired PGR5 function increases susceptibility to photodamage under submergence.

**Fig. 8.**
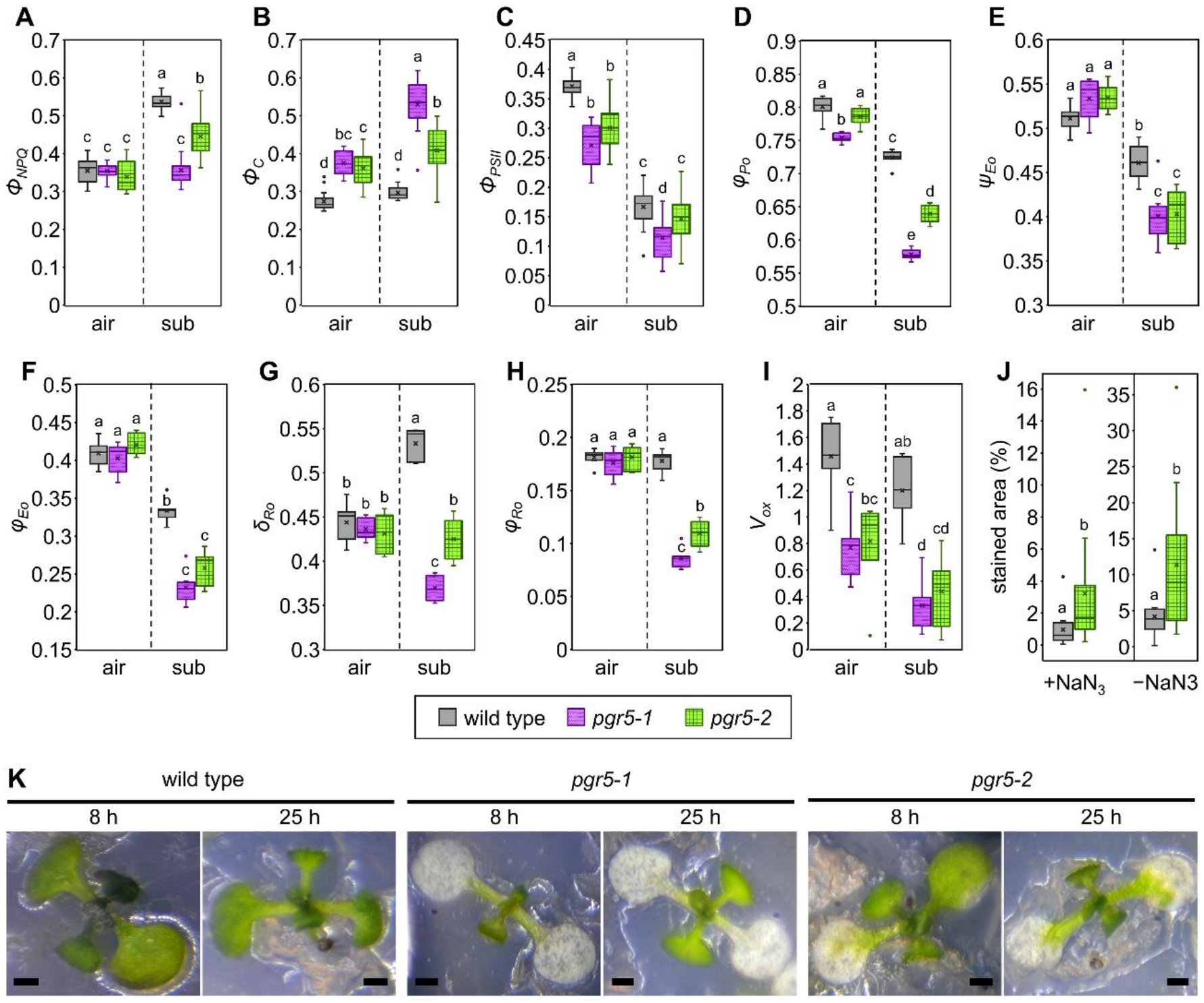
Comparison of *pgr5-2*, a weak allele of *PGR5*, with wild type and *pgr5-1* under submergence. (A–C) (A) *Φ_NPQ_*, (B) *Φ_C_*, and (C) *Φ_PSII_* after 10 min of actinic illumination at 157 μmol photons m^−2^ s^−1^ in atmospheric air (air) or under submergence (sub). n = 20 seedlings for each genotype and condition. (D–I) Parameters derived from chlorophyll fluorescence transients and modulated 820-nm reflection kinetics after illumination for 3 h in atmospheric air or under submergence: (D) *φ_Po_*, (E) *ψ_Eo_*, (F) *φ_Eo_*, (G) *δ_Ro_*, (H) *φ_Ro_*, and (I) *V_ox_*. Sample sizes were n = 8 (air) and 7 (sub) for wild type, 8 (air) and 8 (sub) for *pgr5-1*, and 6 (air) and 8 (sub) for *pgr5-2*. (J) NBT-stained area in the presence or absence of NaN_3_. n = 14 seedlings for each genotype and condition. (K) Photobleaching after illumination under submergence for 8 or 25 h, followed by incubation in air for 68 or 51 h, respectively. Seedlings were continuously illuminated at 100 μmol photons m^−2^ s^−1^ throughout the submergence and subsequent incubation in air. All experiments were performed using 7-d-old seedlings. In (A–J), boxes indicate the interquartile range, horizontal lines indicate medians, crosses indicate means, whiskers extend to the minimum and maximum values within 1.5 times the interquartile range, and points indicate outliers. In (A–I), different letters indicate significant differences among all genotype × treatment combinations within each panel according to Tukey’s HSD test (P < 0.05). In (J), Tukey’s HSD test was performed separately for each NaN_3_ condition, and different letters indicate significant differences among genotypes within each condition (P < 0.05).

## Discussion

In this study, we investigated the effects of submergence on the photosynthetic machinery in *A. thaliana* seedlings. Submergence of wild-type seedlings decreased Φ*_PSII_* and *q_P_* and increased Φ*_NPQ_* under moderate actinic light (Fig. S2), indicating enhanced reduction of Q_A_, attenuated linear electron transport, and increased regulated thermal energy dissipation under submergence. External addition of HCO_3_^−^ to the submergence solution suppressed these changes (Fig. 2 and Fig. 3), suggesting that restricted CO_2_ availability is a major cause of these photosynthetic responses. Submergence-induced CO_2_ limitation is expected to decrease the consumption of NADPH and ATP by the CBB cycle. Under such conditions, limited NADP^+^ regeneration may increase reduction pressure on the photosynthetic electron transport chain, whereas decreased ATP consumption may favor formation of the trans-thylakoid ΔpH required for qE induction. Analysis of *npq1-2* and *npq4-1* showed that the xanthophyll cycle and, particularly, PSBS play important roles in the enhancement of NPQ under submergence. Moreover, the *pgr5* mutations suppressed NPQ induction under submergence (Fig. S2A, Fig. 3A, Fig. 8A, and Fig. S5A), indicating an important contribution of PGR5 to qE development under these conditions. Because PGR5 contributes to trans-thylakoid ΔpH formation, the reduced NPQ in *pgr5* mutants likely reflects impaired ΔpH-dependent induction of qE under CO_2_-limited conditions.

In the wild type, prolonged illumination under submergence led to a gradual decrease in *F_v_*/*F_m_*(Fig. 4A), indicating PSII photoinhibition. This photoinhibition appears to result in decreased efficiency of electron transport from PSII to downstream electron acceptors, as indicated by decreased φ*_Eo_* (Fig. 5D). By contrast, increased δ*_Ro_*(Fig. 5E) may reflect a largely retained capacity for downstream electron transport toward PSI end acceptors relative to the reduced electron input from PSII. Consequently, the overall efficiency of electron transport from PSII to PSI end acceptors, as indicated by φ*_Ro_* (Fig. 5F), appears to be largely maintained after illumination under submergence. Consistent with this interpretation, *MR*/*MR_0_* kinetics and *V_ox_* in the wild type showed little change (Fig. 5G and H), suggesting that PSI is effectively protected from photodamage under these conditions.

The addition of HCO_3_^−^ did not alleviate PSII photoinhibition in the wild type during 2 h of illumination under submergence (Fig. 4B). One possible explanation is that a single addition of 10 mM HCO_3_^−^ at the beginning of the experiment did not provide a constant supply of CO_2_ available for photosynthesis throughout the illumination period, because CO_2_ availability in the solution may change with photosynthetic CO_2_ consumption, equilibration, and diffusion. Alternatively, PSII photoinhibition in submerged wild-type plants may not be caused primarily by CO_2_ limitation but may also involve other consequences of restricted gas exchange. ROS are known to promote PSII photoinhibition primarily by inhibiting the repair of photodamaged PSII, including the de novo synthesis of the D1 protein (Nishiyama *et al*., 2011, 2026). Thus, changes in cellular redox and O_2_ conditions during prolonged submergence may contribute to suppression of PSII repair independently of the direct effects of CO_2_ limitation. Restricted gas exchange is also known to alter internal O_2_ and CO_2_ dynamics in leaves, as exemplified by CAM plants, in which photosynthetically generated O_2_ can accumulate during periods of daytime stomatal closure (Lüttge, 2004). Whether comparable changes in internal O_2_ contribute to PSII photoinhibition during submergence in terrestrial C_3_ plants remains to be determined.

In *npq1-2* and *npq4-1*, PSII photoinhibition after illumination under submergence was more pronounced than in the wild type (Fig. 4A). In *npq4-1*, decreased Φ*_NPQ_* was accompanied by increased Φ*_C_* (Fig. S2 and Fig. 3), indicative of enhanced non-regulated energy dissipation. Increased Φ*_C_* reflects a greater fraction of absorbed excitation energy that is neither used photochemically nor dissipated through regulated NPQ and is therefore potentially associated with an increased risk of photodamage (Hendrickson *et al*., 2004; Guadagno *et al*., 2010). Consistent with the enhanced PSII photoinhibition, electron transport downstream of Q_A_, as indicated by decreased ψ*_Eo_* (Fig. 5C), was also impaired in the *npq* mutants, resulting in a decreased overall efficiency of electron transport from PSII to PSI end acceptors (Fig. 5F). Nevertheless, electron transfer toward PSI end acceptors appeared relatively well preserved (Fig. 5E), and no significant decrease in *V*_ox_ was observed, suggesting that PSI itself was not substantially impaired. In *npq4-1*, HCO_3_^−^ addition partially mitigated both the increase in Φ*_C_* (Fig. 3B) and the enhanced PSII photoinhibition (Fig. 4B), suggesting that CO_2_ limitation increases susceptibility to photodamage when qE-dependent energy dissipation is impaired. These results underscore the importance of qE induction under CO_2_ limitation for reducing excitation pressure on PSII and minimizing photodamage during submergence. The protective role of qE was also evident during prolonged illumination under submergence, which induced cotyledon bleaching more prominently in the *npq* mutants than in the wild type (Fig. 7).

The *pgr5-1* mutant showed substantially stronger PSII photoinhibition than *npq1-2* and *npq4-1* after illumination under submergence (Fig. 4A). Although *pgr5-1* has been reported to carry a second-site mutation that decreases Chl content (Wada *et al*., 2021), *pgr5-2*, a weaker allele of *PGR5* (Yamamoto and Shikanai, 2019), also exhibited pronounced PSII photoinhibition (Fig. 8F), O_2_^−^ accumulation (Fig. 8J), and photobleaching after illumination under submergence (Fig. 8K). These observations support the conclusion that loss of PGR5 function itself strongly increases susceptibility to photodamage during submergence. The reduced Φ*_NPQ_* observed in both *pgr5* alleles (Fig. 8A and Fig. S5A) suggests that insufficient qE contributes to their increased PSII photoinhibition. However, the particularly severe phenotype of the *pgr5* mutants compared with the *npq* mutants indicates that the photoprotective role of PGR5 cannot be explained solely by its effect on NPQ.

Consistent with this view, *pgr5-1* and *pgr5-2* showed pronounced impairment of PSI-associated electron transport after illumination under submergence. In contrast to the increased δ*_Ro_* observed in the *npq* mutants as well as the wild type, δ*_Ro_* was markedly decreased in *pgr5-1* (Fig. 5E), indicating that electron transfer toward PSI end acceptors was specifically compromised. Consistent with this distinct response, MR analysis revealed a pronounced decrease in *V_ox_* only in *pgr5* mutant (Fig. 5H and Fig. 8I), further supporting severe impairment of PSI-associated electron transport under submergence. Thus, although impaired qE may contribute to the enhanced photodamage in *pgr5* mutants, the distinct impairment of PSI-associated electron transport suggests an additional photoprotective role of PGR5 beyond its contribution to qE induction. PGR5 is known to be essential for maintaining PSI in an oxidized state and preventing over-reduction of the PSI acceptor side (Shimakawa and Miyake, 2018), although the mechanistic relationship between PGR5 and CEF remains unresolved (Munekage *et al*., 2002; Nandha *et al*., 2007; Maekawa *et al*., 2024). Loss of PGR5-dependent regulation may weaken ΔpH-dependent photosynthetic control, increasing electron pressure on PSI when CO_2_ assimilation is restricted and thereby promoting over-reduction of the PSI acceptor side and ROS formation. Indeed, both *pgr5-1* and *pgr5-2* showed enhanced NBT staining after illumination under submergence (Fig. 6, Fig. 8J, and Fig. S6), supporting increased O_2_^−^ accumulation in the absence of normal PGR5 function.

ROS accumulation may further aggravate PSII photoinhibition in *pgr5* mutants by suppressing PSII repair. Oxidative stress has been shown to inhibit the synthesis of proteins required for PSII repair, particularly the D1 protein, thereby slowing recovery from photodamage (Nishiyama *et al*., 2011, 2026). Thus, the severe PSII photoinhibition observed in *pgr5* mutants may result from the combined effects of increased excitation pressure on PSII, impaired regulation of PSI electron transport, enhanced ROS production, and inhibition of PSII repair. The strong photobleaching observed in both *pgr5* alleles after illumination under submergence is consistent with such cumulative and largely irreversible photodamage. However, given the signaling functions of chloroplast-derived ROS (Dietz *et al*., 2016; Foyer and Hanke, 2022), it is also possible that ROS-triggered cell-death responses contribute to the development of photobleaching, although this possibility remains to be investigated.

Interestingly, the spatial pattern of ROS accumulation did not coincide with that of visible photobleaching in the *pgr5* mutants. NBT staining was particularly pronounced at the tips of developing true leaves (Fig. 6A and Fig. S6), whereas bleaching after prolonged illumination under submergence occurred predominantly in the cotyledons (Fig. 7 and Fig. 8K). This discrepancy suggests that the extent of visible tissue damage is not determined solely by the local level of ROS accumulation, but may also depend on organ-specific susceptibility to photooxidative stress. For example, recent work has linked ROS accumulation with irreversible cotyledon bleaching under heat-induced chloroplast stress (Qi *et al*., 2026). Together with our observation that cotyledons of the submerged *pgr5* mutants underwent pronounced bleaching despite weaker NBT staining than developing true leaves, this finding raises the possibility that cotyledons are particularly susceptible to irreversible chloroplast damage or Chl loss under photooxidative stress.

Overall, our results demonstrate that terrestrial plants activate multiple photoprotective responses to cope with the severe restriction of CO_2_ availability imposed by submergence. qE-dependent energy dissipation limits excitation pressure and protects PSII, whereas PGR5 plays a broader role in maintaining photosynthetic electron transport and protecting PSI in addition to supporting qE induction. When these protective mechanisms are compromised, illumination under submergence leads to enhanced photoinhibition, ROS accumulation, and ultimately irreversible tissue damage. Thus, coordinated regulation of excitation energy dissipation and photosynthetic electron transport is critical for maintaining the integrity of the photosynthetic apparatus during submergence.

## Supplementary data

The following supplementary data are available with this preprint.

Fig. S1. Light-intensity dependence of NPQ induction in *Arabidopsis thaliana*.

Fig. S2. Effects of submergence on chlorophyll fluorescence parameters in wild-type and mutant plants.

Fig. S3. Fv/Fm in wild-type and mutant seedlings after illumination in air or submergence in darkness.

Fig. S4. Nitroblue tetrazolium staining in wild-type and mutant seedlings under dark conditions.

Fig. S5. Chlorophyll fluorescence and modulated 820-nm reflection kinetics in wild type, *pgr5-1*, and *pgr5-2* in air and under submergence.

Fig. S6. Nitroblue tetrazolium staining in wild-type and *pgr5-2* seedlings under submergence.

## Acknowledgements

We thank Krishna K. Niyogi (University of California, Berkeley) for providing the *npq1-2* and *npq4-1* seeds and Toshiharu Shikanai (Kyoto University) for providing the *pgr5-1* and *pgr5-2* seeds. ChatGPT (OpenAI; GPT-6.2 Sol) was used to assist with English language editing and refinement of scientific wording. The authors critically reviewed and revised the suggested text and take full responsibility for the final content of the manuscript.

## Author contributions

KK conceived the project, designed and performed experiments, analyzed the data, and wrote the manuscript. BS and IO performed experiments. HW supervised the project and edited the manuscript.

## Data availability

The data supporting the findings of this study are available within the article and its supplementary data, and additional data are available from the corresponding author upon reasonable request.

## References

1. Badger MR, Kaplan A, Berry JA. 1980. Internal inorganic carbon pool of *Chlamydomonas reinhardtii*: Evidence for a carbon dioxide-concentrating mechanism. Plant Physiology 66, 407–413.

2. Badger MR, Price GD. 1992. The CO_2_ concentrating mechanism in cyanobacteria and microalgae. Physiologia Plantarum 84, 606–615.

3. Baker NR. 2008. Chlorophyll fluorescence: a probe of photosynthesis in vivo. Annual Review of Plant Biology 59, 89–113.

4. Chaux F, Peltier G, Johnson X. 2015. A security network in PSI photoprotection: regulation of photosynthetic control, NPQ and O2 photoreduction by cyclic electron flow. Frontiers in Plant Science 6, 875.

5. D’Alessandro S, Beaugelin I, Havaux M. 2020. Tanned or sunburned: How excessive light triggers plant cell death. Molecular plant 13.

6. Degen GE, Jackson PJ, Proctor MS, Zoulias N, Casson SA, Johnson MP. 2023. High cyclic electron transfer via the PGR5 pathway in the absence of photosynthetic control. Plant Physiology 192, 370–386.

7. Degen GE, Johnson MP. 2024. Photosynthetic control at the cytochrome b6f complex. The Plant Cell 36, 4065–4079.

8. Dietz K-J, Turkan I, Krieger-Liszkay A. 2016. Redox– and Reactive Oxygen Species-Dependent Signaling into and out of the Photosynthesizing Chloroplast. Plant Physiology 171, 1541–1550.

9. Finazzi G, Johnson GN, Dallosto L, Joliot P, Wollman F-A, Bassi R. 2004. A zeaxanthin-independent nonphotochemical quenching mechanism localized in the photosystem II core complex. Proceedings of the National Academy of Sciences 101, 12375–12380.

10. Foyer CH, Hanke G. 2022. ROS production and signalling in chloroplasts: cornerstones and evolving concepts. The Plant Journal 111, 642–661.

11. Guadagno CR, Virzo De Santo A, D’Ambrosio N. 2010. A revised energy partitioning approach to assess the yields of non-photochemical quenching components. Biochimica et Biophysica Acta 1797, 525–530.

12. Hendrickson L, Furbank RT, Chow WS. 2004. A simple alternative approach to assessing the fate of absorbed light energy using chlorophyll fluorescence. Photosynthesis Research 82, 73–81.

13. Hothorn T, Bretz F, Westfall P. 2008. Simultaneous inference in general parametric models. Biometrical Journal 50, 346–363.

14. Ikematsu S, Umase T, Shiozaki M, Nakayama S, Noguchi F, Sakamoto T, Hou H, Gohari G, Kimura S, Torii KU. 2023. Rewiring of hormones and light response pathways underlies the inhibition of stomatal development in an amphibious plant Rorippa aquatica underwater. Current biology: CB 33, 543–556.e4.

15. Joliot P, Alric J. 2013. Inhibition of CO_2_ fixation by iodoacetamide stimulates cyclic electron flow and non-photochemical quenching upon far-red illumination. Photosynthesis Research 115, 55–63.

16. Kalituho L, Beran KC, Jahns P. 2007. The transiently generated nonphotochemical quenching of excitation energy in Arabidopsis leaves is modulated by zeaxanthin. Plant Physiology 143, 1861–1870.

17. Keeley JE. 1998. CAM photosynthesis in submerged aquatic plants. The Botanical Review 64, 121–175.

18. Koga H, Ikematsu S, Kimura S. 2024. Diving into the water: Amphibious plants as a model for investigating plant adaptations to aquatic environments. Annual Review of Plant Biology 75, 579–604.

19. Li XP, Björkman O, Shih C, Grossman AR, Rosenquist M, Jansson S, Niyogi KK. 2000. A pigment-binding protein essential for regulation of photosynthetic light harvesting. Nature 403, 391–395.

20. Li X-P, Gilmore AM, Caffarri S, Bassi R, Golan T, Kramer D, Niyogi KK. 2004. Regulation of photosynthetic light harvesting involves intrathylakoid lumen pH sensing by the PsbS protein. The Journal of Biological Chemistry 279, 22866–22874.

21. Lüttge U. 2004. Ecophysiology of crassulacean acid metabolism (CAM). Annals of Botany 93, 629–652.

22. Maekawa S, Ohnishi M, Wada S, Ifuku K, Miyake C. 2024. Enhanced Reduction of Ferredoxin in PGR5-Deficient Mutant of Arabidopsis thaliana Stimulated Ferredoxin-Dependent Cyclic Electron Flow around Photosystem I. International Journal of Molecular Sciences 25, 2677.

23. Maxwell K, Johnson GN. 2000. Chlorophyll fluorescence—a practical guide. Journal of Experimental Botany 51, 659–668.

24. Mommer L, Visser EJW. 2005. Underwater photosynthesis in flooded terrestrial plants: A matter of leaf plasticity. Annals of Botany 96, 581–589.

25. Munekage Y, Hojo M, Meurer J, Endo T, Tasaka M, Shikanai T. 2002. PGR5 is involved in cyclic electron flow around photosystem I and is essential for photoprotection in Arabidopsis. Cell 110, 361–371.

26. Murata N, Takahashi S, Nishiyama Y, Allakhverdiev SI. 2007. Photoinhibition of photosystem II under environmental stress. Biochimica Et Biophysica Acta 1767, 414–421.

27. Murchie EH, Lawson T. 2013. Chlorophyll fluorescence analysis: a guide to good practice and understanding some new applications. Journal of Experimental Botany 64, 3983–3998.

28. Nandha B, Finazzi G, Joliot P, Hald S, Johnson GN. 2007. The role of PGR5 in the redox poising of photosynthetic electron transport. Biochimica Et Biophysica Acta 1767, 1252–1259.

29. Nishiyama Y, Allakhverdiev SI, Murata N. 2011. Protein synthesis is the primary target of reactive oxygen species in the photoinhibition of photosystem II. Physiologia Plantarum 142, 35–46.

30. Nishiyama Y, Jimbo H, Murata N. 2026. Elongation factors regulate the repair of photosystem II oxido-reductively. Trends in Plant Science 31, 32–42.

31. Niyogi KK, Grossman AR, Björkman O. 1998. Arabidopsis mutants define a central role for the xanthophyll cycle in the regulation of photosynthetic energy conversion. The Plant Cell 10, 1121–1134.

32. Osmond CB. 1978. Crassulacean Acid Metabolism: A Curiosity in Context. Annual Review of Plant Biology 29, 379–414.

33. Oxborough K, Baker NR. 1997. Resolving chlorophyll a fluorescence images of photosynthetic efficiency into photochemical and non-photochemical components – calculation of qP and Fv′/Fm′ without measuring Fo′. Photosynthesis Research 54, 135–142.

34. Qi S, Cui C, Xia J, Li M, Li M, Jeon J, Kim C. 2026. Biogenic retrograde signaling via GUN1 ensures thermotolerant chloroplast biogenesis during seedling establishment in *Arabidopsis thaliana*. Journal of Integrative Plant Biology 68, 587–606.

35. R Core Team. 2025. R: A language and environment for statistical computing. Vienna, Austria: R Foundation for Statistical Computing.

36. Rao MV, Davis KR. 1999. Ozone-induced cell death occurs via two distinct mechanisms in Arabidopsis: the role of salicylic acid. The Plant Journal 17, 603–614.

37. Ruban AV. 2016. Nonphotochemical chlorophyll fluorescence quenching: Mechanism and effectiveness in protecting plants from photodamage. Plant Physiology 170, 1903–1916.

38. Schindelin J, Arganda-Carreras I, Frise E, et al. 2012. Fiji: an open-source platform for biological-image analysis. Nature Methods 9, 676–682.

39. Shimakawa G, Miyake C. 2018. Oxidation of P700 Ensures Robust Photosynthesis. Frontiers in Plant Science 9.

40. Sidhiq DF, Ikematsu S, Li G, et al. 2026. Chloroplast differentiation in epidermal cells: an environmental response supporting submerged photosynthesis in *Rorippa aquatica*. The New Phytologist 250, 1598–1618.

41. Sonoike K. 2025. Photoinhibition and protection of photosystem I. Plant & Cell Physiology 66, 1562–1574.

42. Stirbet A, Govindjee null. 2012. Chlorophyll a fluorescence induction: a personal perspective of the thermal phase, the J-I-P rise. Photosynthesis Research 113, 15–61.

43. Strasser RJ, Tsimilli-Michael M, Qiang S, Goltsev V. 2010. Simultaneous in vivo recording of prompt and delayed fluorescence and 820-nm reflection changes during drying and after rehydration of the resurrection plant *Haberlea rhodopensis*. Biochimica et Biophysica Acta 1797, 1313–1326.

44. Todorenko D, Timofeev N, Kovalenko I, Kukarskikh G, Matorin D, Antal T. 2019. Chromium effects on photosynthetic electron transport in pea (Pisum sativum L.). Planta 251, 11.

45. Valentovičová K, Demecsová L, Liptáková Ľ, Zelinová V, Tamás L. 2022. Inhibition of peroxidases and oxidoreductases is crucial for avoiding false-positive reactions in the localization of reactive oxygen species in intact barley root tips. Planta 255, 69.

46. Wada S, Amako K, Miyake C. 2021. Identification of a novel mutation exacerbated the PSI photoinhibition in *pgr5/pgrl1* mutants; caution for overestimation of the phenotypes in Arabidopsis *pgr5-1* mutant. Cells 10, 2884.

47. Yamamoto H, Shikanai T. 2019. PGR5-Dependent Cyclic Electron Flow Protects Photosystem I under Fluctuating Light at Donor and Acceptor Sides. Plant Physiology 179, 588–600.

48. Yamori W, Shikanai T. 2016. Physiological functions of cyclic electron transport around photosystem I in sustaining photosynthesis and plant growth. Annual Review of Plant Biology 67, 81–106.

