## supplementary data for "Distinct roles of qE and PGR5 in protecting the photosynthetic machinery under submergence in *Arabidopsis thaliana*"


### Supplementary Figures (Fig. S1–S6)

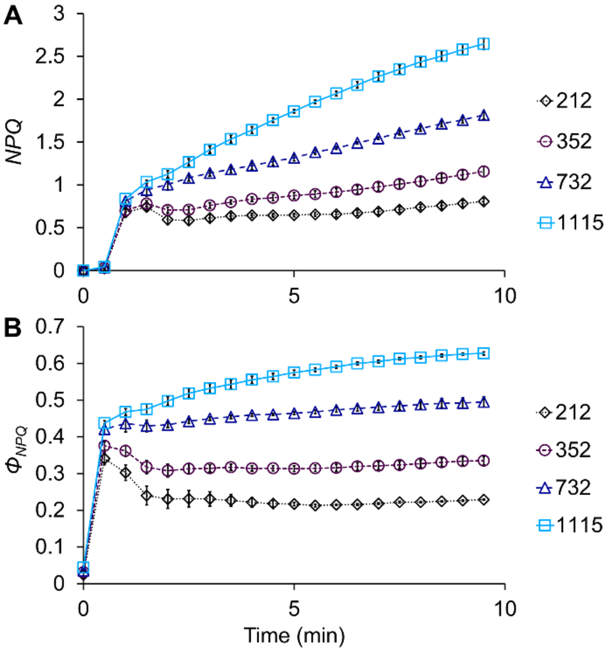


**Fig. S1. Light-intensity dependence of NPQ induction in *Arabidopsis thaliana*.**

Kinetics of (A) *NPQ* and (B) $\Phi_{NPQ}$ in 21-d-old wild-type plants during illumination with actinic light at 212, 352, 732, or 1115 μmol photons $m^{-2}$ $s^{-1}$. Data are presented as means ± SE (n = 3 independent plants).

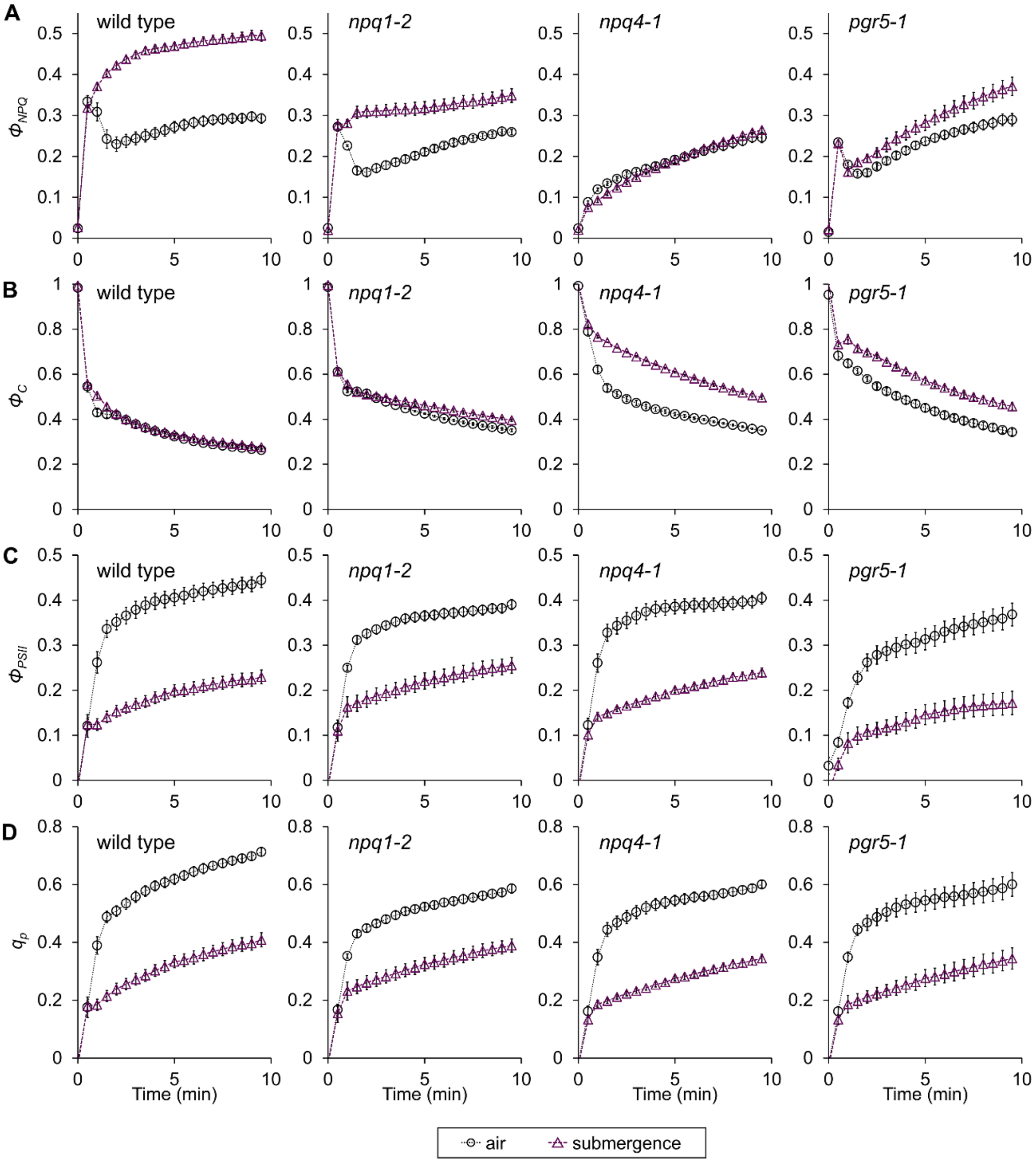


**Fig. S2. Effects of submergence on chlorophyll fluorescence parameters in wild-type and mutant plants.**

Kinetics of (A) $\Phi_{NPQ}$, (B) $\Phi_C$, (C) $\Phi_{PSII}$, and (D) $q_P$ in 21-d-old wild-type, e, *npq1-2*, *npq4-1*, and *pgr5-1* plants in atmospheric air or under submergence. Dark-adapted plants were illuminated with actinic light at 212 μmol photons $m^{-2}$ $s^{-1}$. Data are presented as means ± SE (n = 4 independent plants). The atmospheric-air data are the same as those shown in Fig. 1.

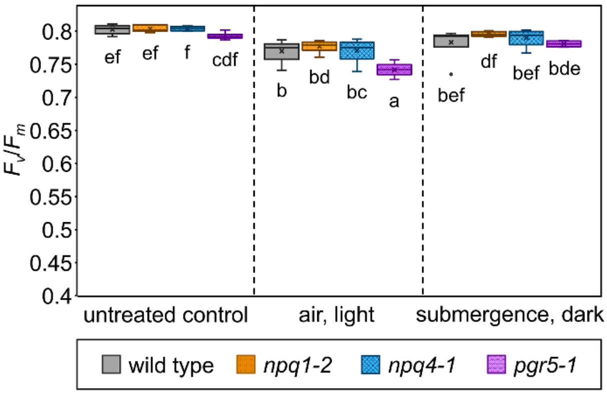


**Fig. S3. Fv/Fm in wild-type and mutant seedlings after illumination in air or submergence in darkness.**

7-d-old wild-type, *npq1-2*, *npq4-1*, and *pgr5-1* seedlings were left untreated (control), illuminated in air at 100 μmol photons $m^{-2}$ $s^{-1}$ for 4 h (air, light), or maintained under submergence in darkness for 4 h (submergence, dark). Following the treatments, seedlings were dark-adapted for 20 min before $F_v/F_m$ was measured. Boxes indicate the interquartile range, horizontal lines indicate medians, crosses indicate means, whiskers extend to the minimum and maximum values within 1.5 times the interquartile range, and points indicate outliers. Different letters indicate significant differences among all genotype × treatment combinations according to Tukey’s HSD test ($P < 0.05$). $n = 6$ seedlings for each genotype and treatment.

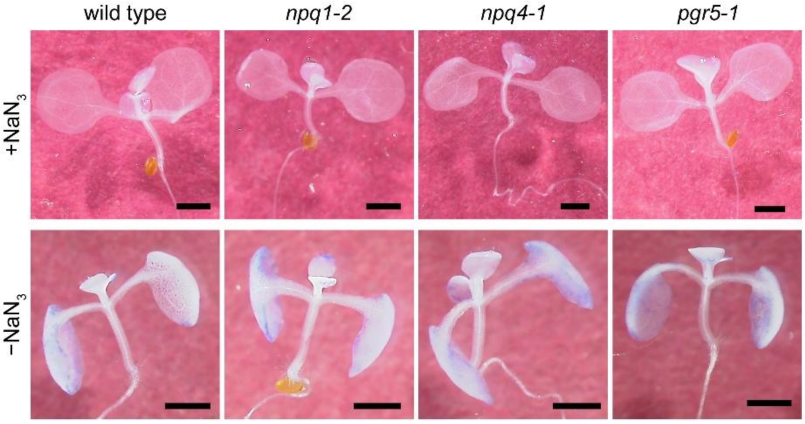


**Fig. S4. Nitroblue tetrazolium (NBT) staining in wild-type and mutant seedlings under dark conditions.**

7-d-old wild-type, *npq1-2*, *npq4-1*, and *pgr5-1* seedlings were stained with NBT in the presence or absence of $NaN_3$ for 15 min in darkness. Scale bar = 1 mm.

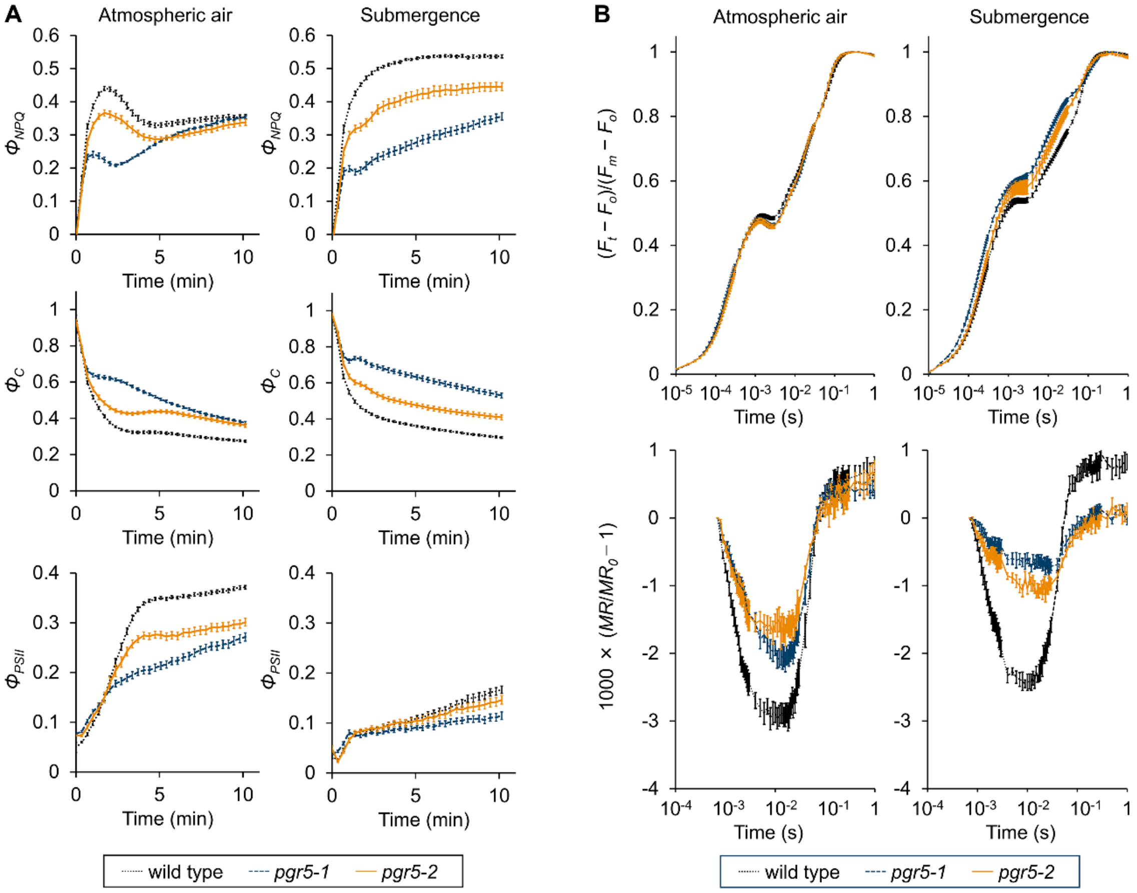



**Fig. S5. Chlorophyll fluorescence and modulated 820-nm reflection kinetics in wild type, *pgr5-1*, and *pgr5-2* in air and under submergence.**

(A) Kinetics of $\Phi_{NPQ}$, $\Phi_C$, and $\Phi_{PSII}$ in 7-d-old wild-type, *pgr5-1*, and *pgr5-2* seedlings in atmospheric air or under submergence. Dark-adapted seedlings were illuminated with actinic light at 157 μmol photons $m^{-2}$ $s^{-1}$ for 10 min. Data are presented as means ± SE (n = 20 seedlings for each genotype and condition). (B) Fast prompt chlorophyll fluorescence and modulated 820-nm reflection (MR) kinetics in 7-d-old wild-type, *pgr5-1*, and *pgr5-2* seedlings after illumination for 3 h in atmospheric air or under submergence, followed by a 20-min dark adaptation. Variable fluorescence was normalized as $(F_t - F_o)/(F_m - F_o)$. MR signals were normalized to the value at 0.7 ms ($MR_0$) and are presented as $1000 \times (MR/MR_0 - 1)$. Data are presented as means ± SE. Sample sizes were n = 8 (air) and 7 (submergence) for wild type, 8 (air) and 8 (submergence) for *pgr5-1*, and 6 (air) and 8 (submergence) for *pgr5-2*.

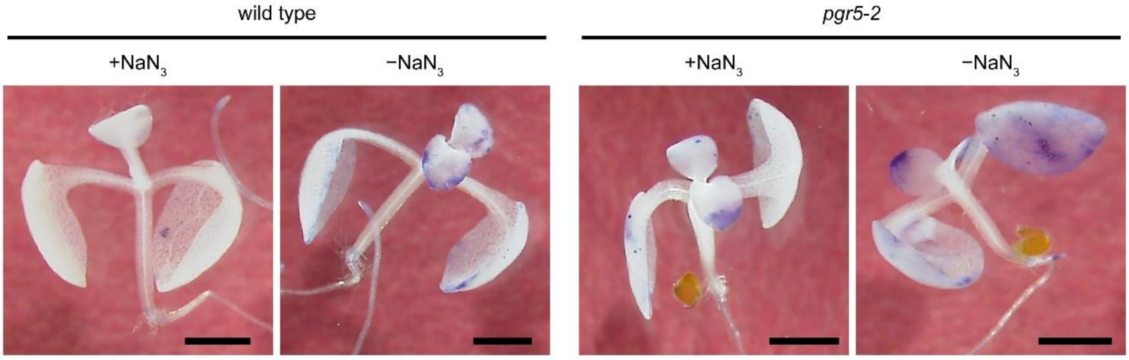


**Fig. S6. Nitroblue tetrazolium (NBT) staining in wild-type and *pgr5-2* seedlings under submergence.**

Representative images of NBT staining in 7-d-old wild-type and *pgr5-2* seedlings in the presence or absence of $NaN_3$ during illumination under submergence. Seedlings were illuminated at 100 μmol photons $m^{-2}$ $s^{-1}$ in NBT staining solution for 15 min. Scale bar = 1 mm.
